# Iron overload disrupts hepatic ketone metabolism and limits systemic ketone availability

**DOI:** 10.64898/2026.12.28.777163

**Authors:** Eshani Karmakar, Niloofar Piri, Richa Garg, Ethan Naquin, William J. Chen, Midhun Sree Manoj, Oleg Kisselev, Jaya P. Gnana-Prakasam

**Affiliations:** Department of Ophthalmology, Saint Louis University, Saint Louis, Missouri, USA; Department of Biochemistry and Molecular Biology, Saint Louis University, Saint Louis, Missouri, USA

**Keywords:** Iron overload, hepatic ketogenesis, ketone body metabolism, β-hydroxybutyrate, PPARα, HMGCS2, BDH1, hereditary hemochromatosis, diabetes, metabolic adaptation

## Abstract

Iron overload has been implicated in the dysregulation of glucose and lipid metabolism, yet its impact on hepatic ketone metabolism and systemic ketone availability remains poorly understood. Here, using complementary dietary, pharmacological, and genetic mouse models, we identify a previously unrecognized link between iron overload and systemic ketone homeostasis. Dietary iron loading and iron dextran administration significantly reduced circulating β-hydroxybutyrate (BHB) and total ketone body concentrations during fasting. Dietary iron loading also reduced circulating ketone levels in experimental models of type 1 and type 2 diabetes. Both dietary iron loading and iron dextran administration suppressed hepatic expression of peroxisome proliferator-activated receptor α (PPARα), mitochondrial 3-hydroxy-3-methylglutaryl-CoA synthase 2 (HMGCS2), and β-hydroxybutyrate dehydrogenase 1 (BDH1) under fed and fasted conditions. Hepatic BDH1 expression declined progressively with increasing duration of iron exposure and was significantly reduced in Hfe-deficient mice, a genetic model of hereditary hemochromatosis. Treatment with the PPARα agonist fenofibrate attenuated iron induced suppression of hepatic HMGCS2 and BDH1 expression in mice and BDH1 expression in HepG2 cells. Furthermore, hepatic HMGCS2 and BDH1 protein levels were significantly reduced in PPARα-deficient mice. In silico analysis identified two putative PPARα/RXRα recognition motifs within the human BDH1 regulatory region, suggesting a potential role for PPARα in the transcriptional regulation of BDH1. Collectively, these findings identify reduced systemic ketone availability as a novel metabolic consequence of iron overload and implicate PPARα dysregulation in the coordinated suppression of hepatic HMGCS2 and BDH1 expression, with potential consequences for metabolic adaptation and energy homeostasis in extrahepatic tissues.

## Introduction

The liver is central to systemic iron homeostasis and metabolic adaptation to fluctuations in energy demand [1,2]. Although iron is indispensable for mitochondrial oxidative metabolism, excessive iron accumulation disrupts cellular redox homeostasis and mitochondrial function [1,3–5]. Hepatic iron overload is a hallmark of hereditary hemochromatosis and a complication of repeated blood transfusions and excessive parenteral iron administration [6–8]. While the contributions of iron accumulation to hepatic oxidative injury and fibrosis are well established [3,4], its consequences on systemic energy metabolism remain incompletely understood. Given the dependence of extrahepatic tissues on liver derived metabolic substrates, iron induced hepatic metabolic dysfunction may have physiological consequences beyond the liver.

Hepatic ketogenesis is a fundamental metabolic adaptation to nutrient deprivation, providing alternative oxidative substrates during periods of limited carbohydrate availability. During fasting, fatty acids mobilized from adipose tissue undergo β-oxidation in hepatic mitochondria, generating acetyl-CoA for ketone body synthesis [9,10]. Mitochondrial 3-hydroxy-3-methylglutaryl-CoA synthase 2 (HMGCS2) catalyzes the rate limiting step of ketogenesis involving the condensation of acetyl-CoA with acetoacetyl-CoA to form HMG-CoA. HMG-CoA lyase (HMGCL) then cleaves HMG-CoA to generate acetoacetate (AcAc), which either is converted to D-β-hydroxybutyrate (BHB) or undergoes spontaneous decarboxylation to acetone. D-β-hydroxybutyrate dehydrogenase 1 (BDH1) mediates the reversible interconversion of AcAc and BHB, coupling ketone metabolism to mitochondrial redox status [9,11–13]. Circulating ketone bodies provide oxidative substrates for the heart, skeletal muscle, and brain [9,14]. Beyond its bioenergetic function, BHB acts as a signaling metabolite that modulates cellular responses to metabolic and oxidative stress [15–17]. Consequently, disruption of hepatic ketone metabolism may compromise the metabolic adaptability of extrahepatic tissues.

Iron overload has been implicated in metabolic dysfunction through its effects on insulin secretion, insulin sensitivity, and substrate utilization [18–20]. Studies in Hfe-deficient mice, a genetic model of hereditary hemochromatosis, have demonstrated increased hepatic glucose production and a shift towards fatty acid oxidation relative to glucose oxidation in skeletal muscle [21,22]. Insulin regulates hepatic ketogenesis in part by suppressing adipose tissue lipolysis and limiting the delivery of fatty acids to the liver [9]. Although these observations establish a link between iron accumulation and substrate utilization, whether iron overload compromises hepatic ketone metabolism and limits systemic ketone availability during fasting and diabetes remains an important unresolved question.

Peroxisome proliferator-activated receptor α (PPARα) coordinates the hepatic transcriptional response to fasting by regulating genes involved in fatty acid oxidation and ketogenesis [23,24]. Although PPARα-dependent transcriptional regulation of Hmgcs2 is well established [25], the contribution of PPARα to the regulation of hepatic Bdh1 expression and the mechanisms underlying this relationship remain incompletely understood [26,27]. We previously demonstrated that iron overload downregulates hepatic PPARα expression and that the PPARα agonist fenofibrate attenuates iron induced oxidative stress and tissue injury in the liver and retina [28,29]. Based on these findings, we hypothesized that iron-mediated suppression of PPARα contributes to the downregulation of hepatic HMGCS2 and BDH1 expression, thereby limiting systemic ketone availability.

Here, using complementary dietary, pharmacological, and genetic mouse models of iron overload, we investigated the impact of systemic iron accumulation on hepatic ketone metabolism. We demonstrate that dietary iron loading and iron dextran administration suppress hepatic PPARα, HMGCS2, and BDH1 expression under both fed and fasted conditions and reduce circulating BHB and total ketone concentrations during fasting. Reduced hepatic BDH1 expression was also evident in Hfe-deficient mice, extending this observation to genetic iron overload. Dietary iron loading further reduced circulating BHB and total ketone concentrations in experimental models of type 1 and type 2 diabetes. Fenofibrate treatment restored hepatic HMGCS2 and BDH1 expression in iron loaded mice, whereas PPARα deficiency reduced the abundance of both enzymes. Collectively, these findings reveal a previously unrecognized link between iron homeostasis and systemic ketone metabolism and implicate PPARα dysregulation in iron induced impairment of hepatic metabolic adaptation, with potential consequences for energy homeostasis in extrahepatic tissues.

## Results

### Systemic iron overload reduces circulating ketone levels during fasting and diabetes

To determine whether systemic iron overload alters circulating ketone availability, we induced iron overload in mice by iron dextran administration intraperitoneally or dietary iron supplementation. Mice received weekly intraperitoneal injections of phosphate buffered saline (PBS) or iron dextran (FeDex) for 8 weeks or were maintained on a standard diet (SD) or high iron diet (HID) for 12 weeks. Perls’ Prussian blue staining revealed substantial hepatic iron deposition in FeDex-treated and HID-fed mice under both fed and fasted conditions (Fig. 1A). Quantification of iron confirmed significantly higher hepatic iron concentrations in both models than in their respective controls. Hepatic iron concentrations did not differ significantly between fed and fasted mice within any treatment group (Fig. 1B).

**Figure 1.**
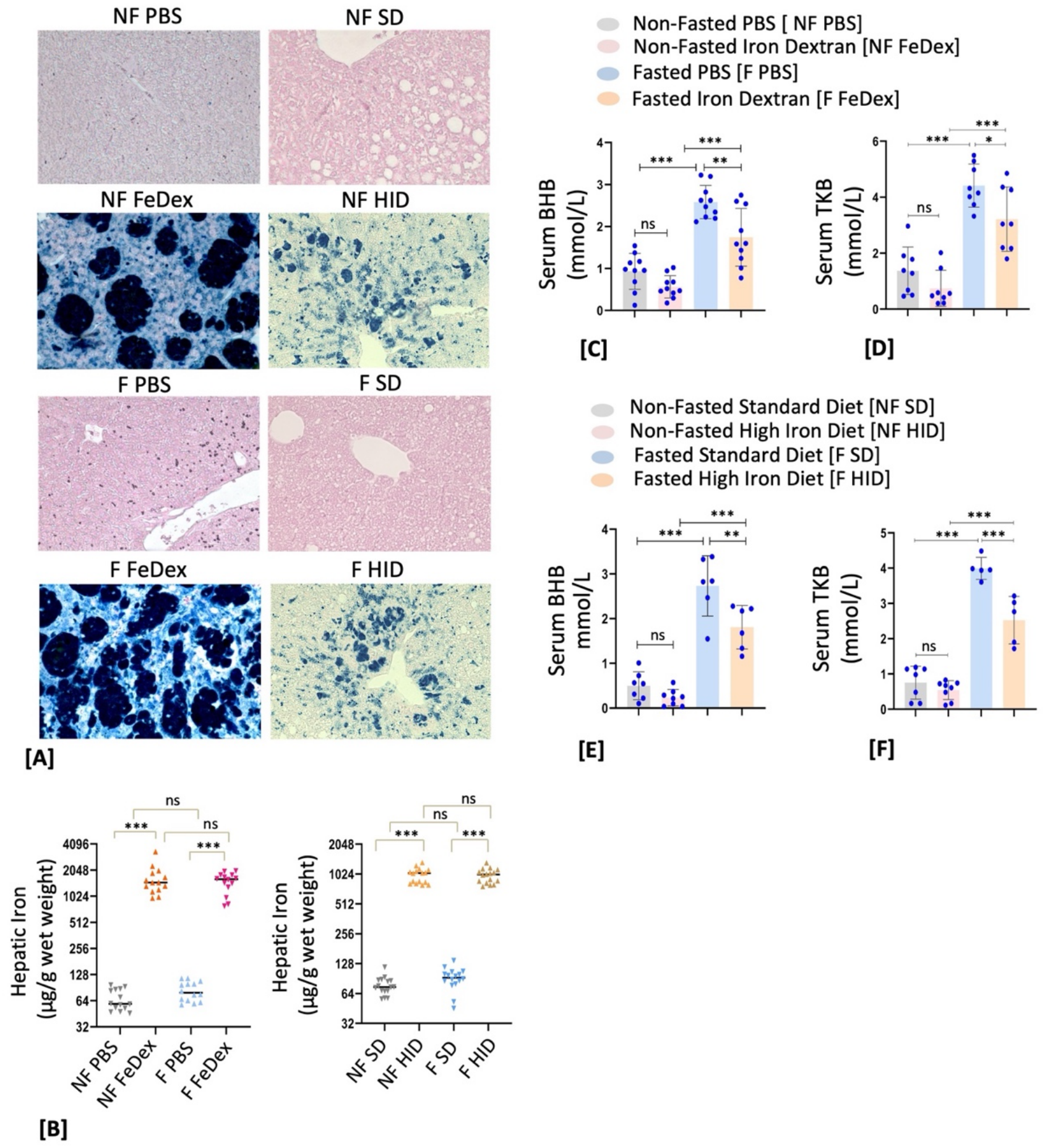
Iron overload reduces serum ketone levels during fasting. Mice received weekly intraperitoneal injections of phosphate buffered saline (PBS) or iron dextran (FeDex) for 8 weeks or were fed a standard diet (SD) or a high iron diet (HID) for 12 weeks. Samples were collected from nonfasted (NF) mice or mice fasted (F) for 48 h in the FeDex study and 24 h in the dietary iron study. (A) Representative liver sections stained with Perls’ Prussian blue to visualize iron deposits. (B) Hepatic iron concentrations expressed as µg of iron per g of wet liver tissue. The left and right panels represent the FeDex and dietary studies respectively. (C,D) Serum D-β-hydroxybutyrate (BHB) and total ketone body (TKB) concentrations in PBS and FeDex treated mice. (E,F) Serum BHB and TKB concentrations in SD or HID fed mice. TKB represents the sum of BHB and acetoacetate concentrations. Serum concentrations are expressed in mmol/L. Data are mean ± SEM (n = 6-15 mice per group); ns, not significant; *P < 0.05, **P < 0.01, ***P < 0.001.

To assess the ketogenic response to fasting, we measured serum BHB and total ketone bodies (TKB, the sum of BHB and AcAc) in fed and fasted mice. Fasting significantly increased serum BHB and TKB concentrations in both control and iron loaded mice. After 48 h of fasting, serum BHB and TKB concentrations were significantly lower in FeDex-treated mice than in PBS-treated controls (Fig. 1C,D). Similarly, after 24 h of fasting, both BHB and TKB concentrations were significantly lower in HID-fed mice than in SD-fed controls (Fig. 1E,F). Under fed conditions, neither BHB nor TKB concentrations differed significantly between iron overload mice and their respective controls (Fig. 1C-F).

Given the effects of iron overload on insulin secretion, insulin sensitivity, and substrate utilization [18–22], we next examined whether dietary iron loading also alters circulating ketone levels in mice with streptozotocin (STZ)-induced diabetes and in db/db diabetic mice. In both diabetic models, liver sections from HID-fed mice showed more extensive iron deposition than those from SD-fed mice (Fig. 2A). Immunoblot analysis further revealed increased hepatic ferritin heavy and light chains, consistent with increased hepatic iron accumulation (Fig. 2B).

**Figure 2.**
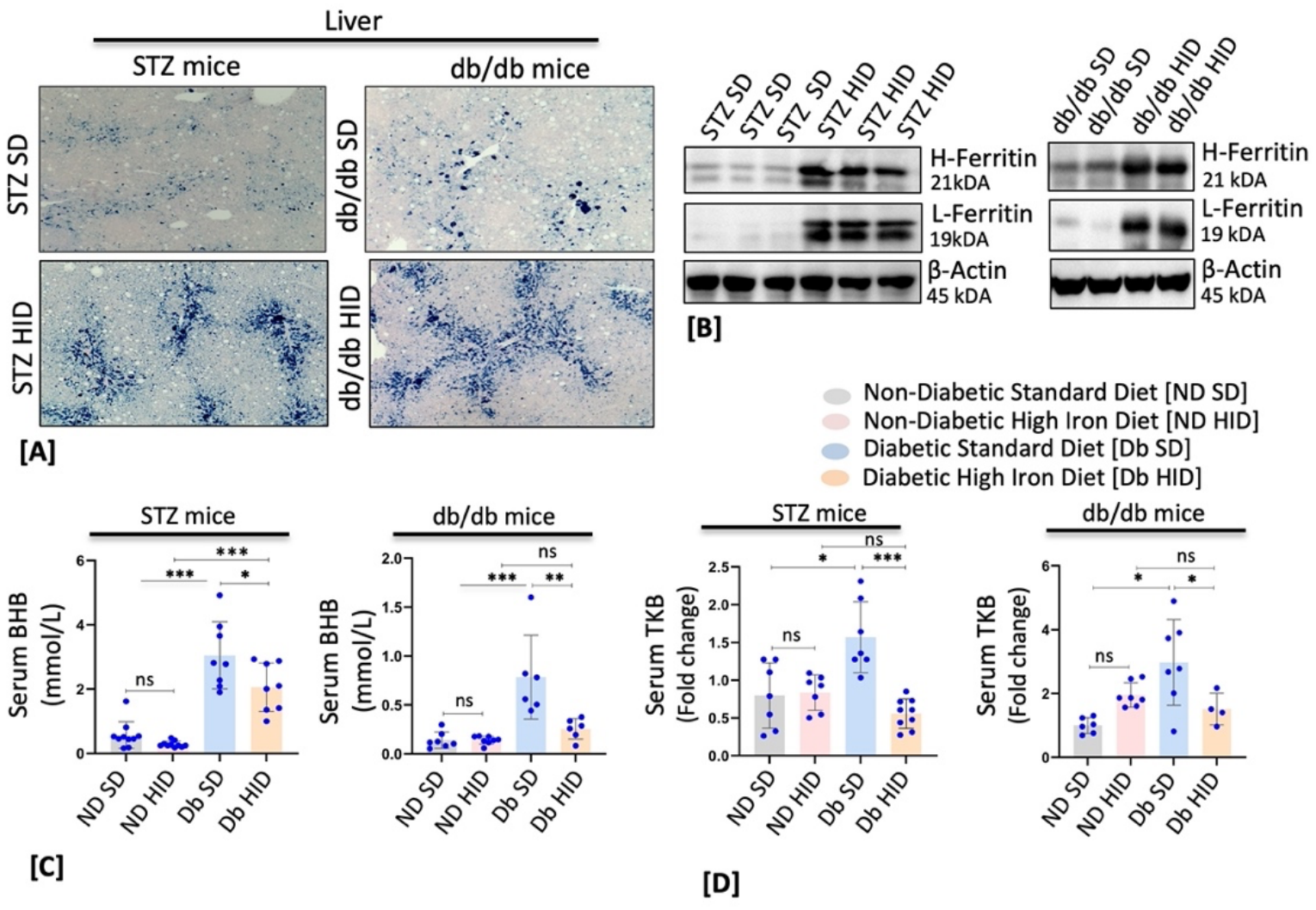
Dietary iron loading reduces circulating ketone levels in diabetic mice. Mice with streptozotocin (STZ)-induced diabetes and db/db diabetic mice were fed a standard diet (SD) or a high iron diet (HID). (A) Representative Perls’ Prussian blue staining of liver sections from diabetic mice. (B) Representative immunoblots of hepatic ferritin heavy and light chains in the two diabetic models. β-Actin served as the loading control. (C) Serum D-β-hydroxybutyrate (BHB) concentrations expressed in mmol/L. (D) Serum total ketone body levels (TKB, BHB plus acetoacetate) expressed as fold change relative to the corresponding nondiabetic SD group. In (C) and (D), the STZ and db/db cohorts are shown on the left and right respectively. Each cohort includes nondiabetic controls (ND) and diabetic mice (Db) maintained on SD or HID. Data are mean ± SEM (n = 6-9 mice per group); ns, not significant; *P < 0.05, **P < 0.01, ***P < 0.001.

Under standard dietary conditions, serum BHB and TKB levels were significantly elevated in both STZ-induced diabetic and db/db mice compared with their respective nondiabetic controls. Dietary iron loading significantly reduced both measures in STZ-induced diabetic and db/db mice. Neither parameter differed significantly between diets in the corresponding nondiabetic controls (Fig. 2C,D). Collectively, these findings demonstrate that systemic iron overload limits circulating ketone availability during fasting and in experimental models of diabetes.

### Iron overload suppresses hepatic PPARα, HMGCS2, and BDH1 expression under fed and fasted conditions

To investigate the molecular basis of reduced circulating ketone levels in fasted iron loaded mice, we examined hepatic HMGCS2 and BDH1 expression, together with PPARα, a central transcriptional regulator of hepatic fatty acid oxidation and ketogenesis [23,24]. Fasting significantly increased hepatic Ppara, Hmgcs2, and Bdh1 mRNA levels in PBS treated mice. FeDex administration significantly reduced the expression of all three genes under both fed and fasted conditions compared with their respective PBS treated controls (Fig. 3A). Immunoblot analysis revealed corresponding reductions in hepatic PPARα, HMGCS2, and BDH1 protein levels, accompanied by increased ferritin heavy and light chain expression (Fig. 3B).

**Figure 3.**
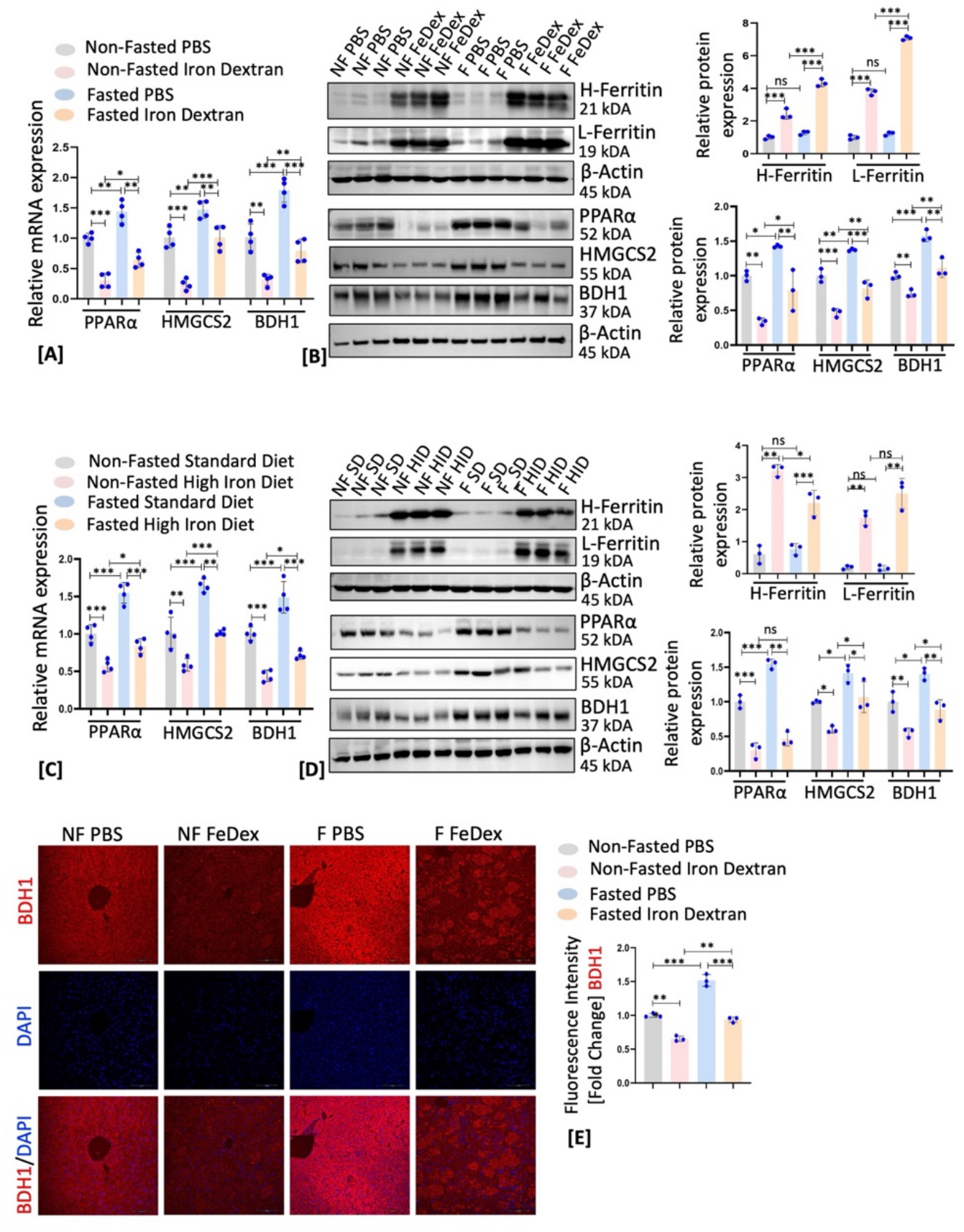
Iron overload suppresses hepatic PPARα, HMGCS2, and BDH1 expression in fed and fasted mice. Mice received phosphate buffered saline (PBS) or iron dextran (FeDex) for 8 weeks or were fed a standard diet (SD) or a high iron diet (HID) for 12 weeks. Livers were collected in the fed state (NF) or after fasting (F) for 48 h in the FeDex study and 24 h in the dietary study. (A,C) Relative hepatic Ppara, Hmgcs2, and Bdh1 mRNA levels measured by RT qPCR and normalized to 18S rRNA in the FeDex and dietary iron studies respectively. (B,D) Representative immunoblots and densitometric analyses of hepatic ferritin heavy and light chains, PPARα, HMGCS2, and BDH1 in the FeDex and dietary iron studies respectively. Protein expression was normalized to β-actin. (E) Representative confocal images of hepatic BDH1 immunofluorescence (red), DAPI-stained nuclei (blue), and merged channels in PBS and FeDex treated mice. The graph shows relative BDH1 fluorescence intensity. Scale bars, 100 µm. Data are mean ± SEM (n = 6 mice per group); ns, not significant; *P < 0.05, **P < 0.01, ***P < 0.001.

Similarly, dietary iron loading significantly reduced hepatic Ppara, Hmgcs2, and Bdh1 mRNA levels under both fed and fasted conditions (Fig. 3C). These changes were accompanied by reduced hepatic PPARα, HMGCS2, and BDH1 protein levels and increased ferritin heavy and light chain expression in HID-fed mice compared with SD-fed controls (Fig. 3D). Quantification of hepatic BDH1 immunofluorescence confirmed significantly lower signal intensity in FeDex-treated mice than in PBS-treated controls under both nutritional conditions (Fig. 3E). Thus, although the reduction in circulating ketone concentrations was evident only during fasting, hepatic PPARα, HMGCS2, and BDH1 expression was suppressed under both fed and fasted conditions.

To examine the temporal relationship between hepatic iron accumulation and BDH1 expression, we compared liver tissues from untreated mice with mice that received FeDex for 1, 2, 4, 6, 8, or 12 weeks. Neither hepatic iron concentration nor BDH1 protein abundance differed significantly from untreated controls at 1 week. By 2 weeks, hepatic iron concentrations were significantly higher and BDH1 protein levels significantly lower than in untreated mice. Both differences persisted at all subsequent time points, with the lowest mean BDH1 abundance at 12 weeks (Supplementary Fig. S1A,B).

We next examined hepatic BDH1 expression in Hfe-deficient mice, a genetic model of hereditary hemochromatosis [21,22]. Liver sections from HFE KO mice showed greater iron deposition than those from wild type controls (Supplementary Fig. S2A). Hepatic Bdh1 mRNA and protein levels were significantly reduced in Hfe-deficient mice (Supplementary Fig. S2B,C), consistent with diminished BDH1 immunoreactivity in liver sections (Supplementary Fig. S2D). Collectively, these findings identify hepatic BDH1 downregulation across dietary, pharmacological, and genetic mouse models of iron overload.

### PPARα agonist fenofibrate attenuates iron induced suppression of hepatic HMGCS2 and BDH1 expression

Based on our previous observation that fenofibrate attenuates iron induced liver injury [28], we investigated whether fenofibrate could restore hepatic ketogenic enzyme expression. We initiated fenofibrate treatment 2 weeks after the first FeDex injection and continued treatment for 4 weeks during ongoing iron administration. Immunoblot analysis revealed that fenofibrate significantly increased hepatic HMGCS2 and BDH1 protein levels in FeDex-treated mice, restoring both enzymes to levels approaching those in PBS-treated controls. Fenofibrate significantly reduced ferritin light chain abundance, whereas the reduction in ferritin heavy chain did not reach statistical significance (Fig. 4A). Hepatic BDH1 fluorescence intensity was also significantly higher in mice treated with FeDex plus fenofibrate than in mice treated with FeDex alone (Fig. 4B).

**Figure 4.**
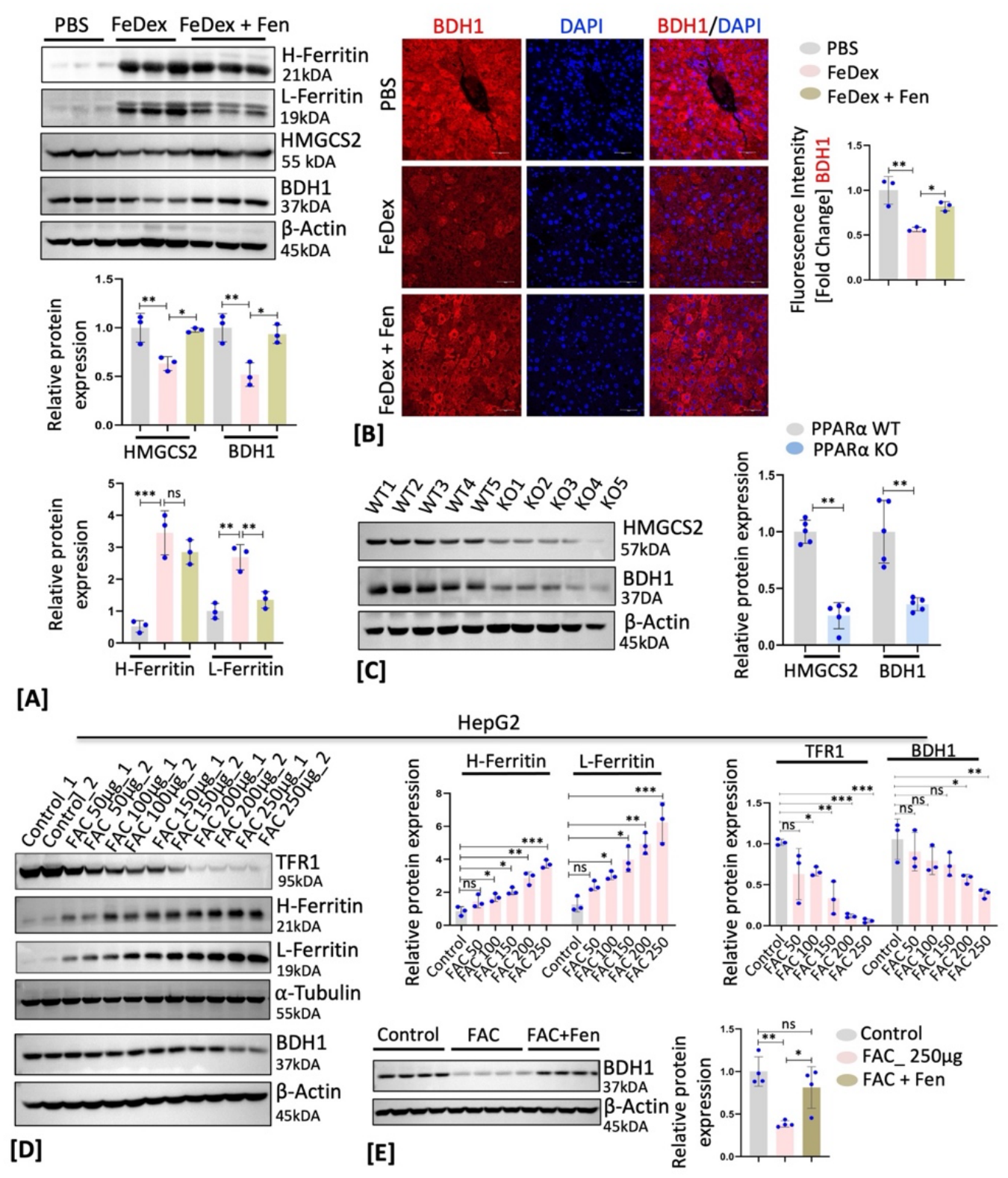
Fenofibrate attenuates iron induced suppression of hepatic HMGCS2 and BDH1 expression. (A) Representative immunoblots and densitometry of liver HMGCS2, BDH1, and ferritin heavy and light chains in mice treated with phosphate buffered saline (PBS), iron dextran (FeDex), or FeDex plus fenofibrate (FeDex+Fen). Fenofibrate treatment was initiated after 2 weeks of FeDex treatment and continued for 4 weeks during ongoing iron loading. (B) Representative liver sections showing BDH1 (red), DAPI-stained nuclei (blue), and merged channels with quantification of BDH1 fluorescence intensity. Scale bars, 40 µm. (C) Representative immunoblots and corresponding densitometric analyses of hepatic HMGCS2 and BDH1 in wild type (WT) and PPARα-knockout (KO) mice. Protein expression was normalized to β-actin. (D) Immunoblots and densitometry of transferrin receptor 1 (TfR1), ferritin heavy and light chains, and BDH1 in HepG2 cells exposed to 0, 50, 100, 150, 200, or 250 µg/mL ferric ammonium citrate (FAC) for 24 h. Loading controls were α-tubulin for TfR1 and ferritin, and β-actin for BDH1. (E) BDH1 immunoblot and densitometry in untreated HepG2 cells and cells treated for 24 h with FAC (250 µg/mL) alone or with fenofibrate (100 µM). β-Actin served as the loading control. Data are presented as mean ± SEM (n = 5-8 mice per group for A-C and four independent experiments performed in triplicate for D and E); ns, not significant; *P < 0.05, **P < 0.01, ***P < 0.001.

To assess the contribution of PPARα to hepatic HMGCS2 and BDH1 expression, we examined their protein levels in PPARα-deficient mice. Both HMGCS2 and BDH1 were significantly reduced in the livers of PPARα-deficient mice compared with wild type controls (Fig. 4C), supporting a role for PPARα in the regulation of both enzymes.

To determine whether the effects of iron on BDH1 expression could be recapitulated in vitro, we treated human hepatoma derived HepG2 cells to increasing concentrations of ferric ammonium citrate (FAC, 50-250 µg/mL) for 24 h as established previously [30]. FAC treatment resulted in a concentration-dependent increase in ferritin heavy and light chain expression and a concomitant reduction in transferrin receptor 1 (TfR1) levels, consistent with cellular iron loading (Fig. 4D). BDH1 protein levels declined with increasing FAC concentrations, with significant reductions at 200 and 250 µg/mL (Fig. 4D). Cotreatment with fenofibrate (100 µM) significantly increased BDH1 expression in cells exposed to 250 µg/mL FAC compared with those treated with FAC alone (Fig. 4E).

Although PPARα-dependent transcriptional regulation of Hmgcs2 is well established [25], the transcriptional regulation of hepatic Bdh1 expression by PPARα remains incompletely understood [26,27]. We screened the human BDH1 regulatory region from −2000 to +100 bp relative to the annotated transcription start site (TSS). The initial EPDnew search identified four putative PPARα/RXRα recognition sites (Supplementary Fig. S3A,B). Subsequent position weight matrix analysis identified two candidate motifs at approximately −973 and −1683 bp upstream of the TSS, with relative scores of 84.65% and 80.02% respectively, exceeding the predefined threshold of 80% (Supplementary Fig. S3C,D).

Together, the restoration of HMGCS2 and BDH1 expression by fenofibrate, coupled with the reduced protein levels of both enzymes in PPARα-deficient mice, implicates PPARα signaling in the dysregulation of hepatic ketone metabolism during iron overload. The identification of putative PPARα/RXRα recognition motifs within the BDH1 regulatory region further suggests a potential mechanism for its transcriptional regulation by PPARα.

## Discussion

The metabolic consequences of systemic iron overload have been studied primarily in the context of oxidative injury, insulin resistance, and dysregulation of glucose and lipid metabolism. Here, we identify a previously unrecognized link between systemic iron overload and hepatic ketone metabolism. Using complementary dietary and pharmacological models of iron overload, we demonstrate that hepatic iron accumulation suppresses the expression of PPARα, HMGCS2, and BDH1 and reduces circulating BHB and total ketone concentrations during fasting. Dietary iron loading also diminished circulating ketone availability in experimental models of type 1 and type 2 diabetes. The reduction in hepatic BDH1 expression across dietary, pharmacological, and genetic models establishes a consistent association between iron accumulation and BDH1 downregulation. Together, these findings implicate impaired PPARα signaling in the dysregulation of hepatic ketone metabolism and the associated reduction in systemic ketone availability.

Previous metabolic profiling of dietary iron overload identified alterations in circulatory 2-/3-hydroxybutyrate, although the analytical method did not distinguish between these potential isomers [31]. A notable finding in the present study is that iron overload suppressed hepatic HMGCS2 and BDH1 expression under both fed and fasted conditions, whereas significant reductions in circulating ketone concentrations were evident only during fasting. Under fed conditions, insulin suppresses adipose tissue lipolysis, limiting fatty acid availability for hepatic ketogenesis. Fasting increases fatty acid mobilization and hepatic mitochondrial β-oxidation, providing substrates for ketone synthesis [9,23,33]. Despite reduced hepatic HMGCS2 and BDH1 expression, circulating ketone concentrations did not differ significantly between iron loaded and control mice under fed conditions, suggesting that residual ketogenic capacity may be sufficient to meet basal metabolic requirements. However, when the demand for ketone production increases during fasting, reduced expression of these enzymes may constrain the hepatic ketogenic response. Although fasting increased circulating ketone concentrations in iron loaded mice, the levels remained significantly lower than those in fasted controls.

The coordinated downregulation of HMGCS2 and BDH1 is particularly relevant given their distinct functions in hepatic ketone metabolism. HMGCS2 regulates the utilization of acetyl-CoA for ketone body synthesis, whereas BDH1 mediates the reversible interconversion of AcAc and BHB in response to mitochondrial redox status [9,11–13]. Hepatocyte-specific deletion of Hmgcs2 prevents fasting induced ketosis [12,13]. In contrast, hepatic BDH1 deficiency can shift ketone output towards AcAc without significantly reducing total ketogenic flux under certain metabolic conditions [11,13]. Interestingly, systemic BDH1 deficiency has been shown to markedly reduce circulating BHB and total ketone concentrations during fasting, despite a modest increase in AcAc levels [32]. The concurrent reductions in circulating BHB and total ketone concentrations, together with the suppression of hepatic HMGCS2 and BDH1 expression, are consistent with impaired hepatic ketogenic capacity during iron overload. Nevertheless, circulating ketone concentrations reflect the balance between hepatic production and peripheral utilization, both of which may be influenced by iron overload [33,34].

The relationship between iron overload and ketone homeostasis is of particular interest in diabetes, given the established effects of excess iron on pancreatic β-cell function, insulin sensitivity, and hepatic glucose metabolism [18–22]. Although impaired insulin secretion and action favor the mobilization of fatty acids from adipose tissue, the conversion of these substrates to ketone bodies depends on the ketogenic capacity of the liver. Consistent with the association between hyperglycemia and elevated circulating ketone concentrations in humans [34,35], both STZ-induced diabetic and db/db mice exhibited increased BHB and total ketone levels under standard dietary conditions. Dietary iron loading reduced circulating ketone levels in both models despite their distinct underlying metabolic abnormalities. These observations identify iron status as a potential determinant of ketone availability in diabetes, with implications for the utilization of alternative energy substrates under conditions of impaired glucose metabolism.

We previously demonstrated that hepatic iron accumulation suppresses PPARα expression and disrupts SIRT3 and β-catenin signaling, contributing to iron induced liver injury [28]. PPARα plays a central role in regulating hepatic fatty acid oxidation and ketogenesis during nutrient deprivation [23,24,33]. The concurrent downregulation of PPARα, HMGCS2, and BDH1 in iron loaded mice, together with reduced expression of both ketogenic enzymes in PPARα-deficient mice, supports a role for PPARα in the coordinated regulation of these enzymes. Iron mediated suppression of PPARα may therefore compromise hepatic metabolic adaptation to fasting by limiting the expression of HMGCS2 and BDH1.

The downregulation of hepatic BDH1 during iron overload has important metabolic implications given its dual role in ketone metabolism and mitochondrial redox homeostasis. Hepatic BDH1 protein levels declined progressively with increasing duration of iron exposure, with a significant reduction evident as early as 2 weeks after initiation of FeDex administration. The reduction in hepatic Bdh1 mRNA and protein levels in Hfe-deficient mice further supports the relevance of this observation to hereditary hemochromatosis. Moreover, the concentration dependent reduction in BDH1 protein levels in FAC treated HepG2 cells demonstrates that the effects of iron on BDH1 expression can be reproduced independent of systemic changes in nutrient availability. By coupling the reduction of AcAc to BHB with the oxidation of NADH to NAD⁺, BDH1 contributes to hepatic mitochondrial redox regulation. Hepatocyte-specific BDH1 deficiency has been shown to impair hepatic fatty acid oxidation, tricarboxylic acid cycle flux, and glucose production [11,13]. Sustained suppression of BDH1 during iron overload may therefore have consequences for hepatic intermediary metabolism beyond alterations in circulating ketone availability.

Although PPARα-dependent transcriptional regulation of Hmgcs2 is well established [25], the mechanisms linking PPARα to hepatic Bdh1 expression remain incompletely understood [26,27]. The reduction in hepatic BDH1 expression in PPARα-deficient mice and its recovery following fenofibrate treatment in iron loaded mice and HepG2 cells support a regulatory role for PPARα. The identification of putative PPARα/RXRα recognition motifs within the human BDH1 regulatory region further suggests that PPARα may modulate BDH1 transcription. Whether PPARα directly binds to these predicted response elements remains to be established.

Fenofibrate treatment increased hepatic HMGCS2 and BDH1 expression despite continued iron loading. Importantly, treatment was initiated 2 weeks after the onset of FeDex administration, a time point at which hepatic iron accumulation and BDH1 downregulation were already evident in our temporal analysis. These findings suggest that iron induced suppression of hepatic ketogenic enzyme expression is pharmacologically reversible. In addition to its established activity as a PPARα agonist, fenofibrate possesses iron chelating properties and attenuates iron induced oxidative stress and tissue injury, as demonstrated in our previous studies [28,29]. Consistent with these observations, fenofibrate treatment reduced hepatic ferritin light chain expression concomitantly with the recovery of HMGCS2 and BDH1 levels. The combined effects of fenofibrate on PPARα signaling and cellular iron homeostasis may therefore contribute to the restoration of hepatic ketogenic enzyme expression during iron overload.

The physiological implications of impaired hepatic ketone metabolism extend beyond the provision of alternative energy substrates. Experimental suppression of hepatic ketogenesis disrupts glucose and lipid homeostasis and increases susceptibility to hepatic injury during dietary lipid excess [13,36]. In extrahepatic tissues, BHB serves as both an oxidative substrate and a signaling metabolite involved in the regulation of cellular redox homeostasis and adaptive stress responses [9,14–17]. Diminished ketone availability during iron overload may therefore affect the capacity of extrahepatic tissues to adapt to metabolic and oxidative stress. Whether similar alterations in ketone metabolism occur in individuals with hereditary hemochromatosis or transfusional iron overload warrants investigation.

In conclusion, systemic iron overload suppresses hepatic HMGCS2 and BDH1 expression and reduces circulating ketone availability during fasting and diabetes. Our findings implicate PPARα dysregulation as a potential mechanism linking iron accumulation to impaired hepatic ketone metabolism and highlight the importance of iron homeostasis in systemic adaptation to metabolic stress.

## Materials and Methods

### Animals

All animal procedures were conducted in compliance with ethical guidelines and were approved by the Saint Louis University Institutional Animal Care and Use Committee. Male and female C57BL/6J mice (The Jackson Laboratory, Bar Harbor, ME) were randomly assigned to experimental groups matched for age, sex, and body weight. Mice were housed under temperature-controlled conditions on a 12-h light/12-h dark cycle with free access to water. At the end of each experiment, mice were anesthetized between 9am-10am to minimize circadian variability, and blood and liver tissue were collected.

### Dietary and pharmacological iron loading

Beginning at 4 weeks of age, mice were fed a standard diet (SD) or a high iron diet (HID) containing 2% carbonyl iron (TD.08496, Harlan Laboratories) for 12 weeks [30]. Diets were replenished every 2 days. Food intake and body weight were monitored throughout the study. In a separate cohort, mice received weekly intraperitoneal injections of iron dextran (FeDex, 1 g/kg body weight) or phosphate buffered saline (PBS) for 8 weeks with the treatment duration from our previous protocol [28].

To assess the response to fasting, mice in each group were studied in the fed state or after food withdrawal for 24 h in the dietary study and 48 h in the FeDex study. For the time course, hepatic iron concentration and BDH1 protein levels were measured in untreated mice and in separate groups of mice after 1, 2, 4, 6, 8, or 12 weeks of weekly FeDex administration.

### Fenofibrate treatment

In a separate 6-week experiment, mice received weekly injections of PBS or FeDex. Beginning 2 weeks after the first FeDex injection, a subset of iron loaded mice received fenofibrate (100 mg/kg body weight, Sigma Cat#F6020) intraperitoneally once daily for 4 weeks while FeDex administration continued [28].

### Genetic mouse models

Heterozygous Hfe mice (Cat#003812, The Jackson Laboratory, Bar Harbor, ME) were intercrossed and offspring were genotyped to identify Hfe-deficient mice and wild type littermates [37]. PPARα knockout (KO) mice (Ppara-tm1Gonz/J, Jackson Laboratory 003580) and the corresponding control 129S4/SvJaeJ mice were kindly provided by Dr. Kyle McCommis.

### Experimental diabetes models

Diabetes was induced in male C57BL/6 mice by intraperitoneal administration of streptozotocin (STZ) [38]. Male db/db mice on the C57BLKS background and age-matched C57BLKS/J controls were obtained from The Jackson Laboratory [38]. In each model, diabetic and nondiabetic mice were fed SD or HID.

### Perls’ Prussian blue staining

Hepatic ferric iron deposition was visualized using the Surgipath Modified Perls’ Prussian Blue Iron Stain Kit (Cat. No. 38016SS7, Leica Biosystems, Richmond, IL, USA) according to the manufacturer’s instructions [39]. Glassware was cleaned with 2 N HCl to minimize iron contamination. Paraffin-embedded liver sections were deparaffinized in three changes of xylene for 3 min each, rehydrated through two changes each of 100% and 95% ethanol (10 dips per change), and rinsed in double distilled water. Sections were incubated in a freshly prepared mixture of equal volumes of 2% hydrochloric acid and 2% aqueous potassium ferrocyanide. After rinsing in double-distilled water, sections were dehydrated through two changes each of 95% and 100% ethanol, cleared in three changes of xylene, and cover slipped with a permanent mounting medium. Bright field images were acquired using a Keyence BZ-X800 microscope.

### Quantification of hepatic iron content

Hepatic iron content was measured using a modified ferrozine colorimetric assay [40,41]. Weighed samples of wet liver tissue were digested in 2 N HCl at 95 °C for 20-30 min. Aliquots of each extract (50 µL) were transferred to a 96-well plate and mixed with 10 µL of ascorbic acid solution to reduce Fe³⁺ to Fe²⁺. Ferrozine reagent (100 µL, Thermo Scientific, 410570010) was then added, and absorbance of the Fe²⁺-ferrozine complex was measured at 562 nm using a Synergy HTX microplate reader (BioTek). Iron concentrations were interpolated from a standard curve prepared with serial dilutions of ferric chloride (0-300 µM). The amount of iron in each sample was calculated from the extract concentration, extraction volume, and dilution factor and divided by the wet weight of the liver sample. Results are expressed as µg Fe/g wet liver tissue.

### Quantification of serum ketone bodies

Total serum ketone bodies were measured using the Autokit Total Ketone Body Assay (Wako Life Sciences Inc., Richmond, VA, Catalog # 415-73301 and 411-73401). Serum β-hydroxybutyrate levels were determined using the LiquiColor reagent kit (StanBio, Boerne, TX, Catalog # 2440-058) according to the manufacturers’ protocols [42]. Concentrations were calculated using the corresponding calibrators and corrected for sample dilution. BHB and TKB concentrations are expressed in mmol/L.

### HepG2 cell culture and treatment

HepG2 cells were maintained in Dulbecco’s modified Eagle medium (Gibco, 11995-065) supplemented with 10% fetal bovine serum (FBS, Cat. No. 16000-044, Gibco, Thermo Fisher Scientific, Grand Island, NY, USA) and 100 U/L penicillin-streptomycin (Gibco, 15140-122) at 37 °C in 5% CO₂ [30]. At approximately 90% confluence, cells were serum starved for 5-6 h and then exposed to 0, 50, 100, 150, 200, or 250 µg/mL ferric ammonium citrate (FAC, Sigma-Aldrich, F5879) for 24 h. In a separate experiment, cells were left untreated or exposed to FAC (250 µg/mL) alone or in combination with fenofibrate (100 µM, Sigma-Aldrich, F6020) for 24 h. Cells were harvested for immunoblotting. Each experiment was performed independently four times, with triplicate cultures per condition in each experiment.

### RNA isolation and quantitative reverse transcription PCR

Total RNA was isolated from mouse liver using TRIzol reagent (Invitrogen, 15596026) and quantified by absorbance at 260 nm. RNA (500 ng) was reverse transcribed using SuperScript IV VILO Master Mix (Invitrogen, 11766050). Quantitative PCR was performed using PowerUp SYBR Green Master Mix (Applied Biosystems, A25742) on a QuantStudio 3 Real-Time PCR System (Applied Biosystems) [30]. Hepatic Ppara, Hmgcs2, and Bdh1 transcript levels were normalized to 18S rRNA and expressed relative to the corresponding control group.

### Protein extraction and immunoblotting

Liver tissue and HepG2 cells were lysed in RIPA buffer (Thermo Scientific, 89900) supplemented with dithiothreitol, phenylmethylsulfonyl fluoride, and protease and phosphatase inhibitors (Cell Signaling Technology, 5872S) [30]. Protein concentrations were determined by bicinchoninic acid assay (Thermo Scientific, 23227). Equal amounts of protein (30 µg per lane) were separated by SDS-PAGE and transferred to nitrocellulose membranes.

Membranes were blocked in 5% fatty acid-free bovine serum albumin (BSA) or 5% nonfat milk for 1-2 h at room temperature and incubated with primary antibodies overnight at 4 °C. Primary antibodies recognized BDH1 (Cat No. ab193156 Abcam, Cambridge, UK, or ProteinTech, 15417-1-AP), HMGCS2 (Cat No. ab137043, Abcam, Cambridge, UK), PPARα (Cat. No. MA5-37652 and PA1822A, Invitrogen, Thermo Fisher Scientific, Waltham, MA, USA), ferritin heavy chain (Cat No. ab65080, Abcam, Cambridge, UK), ferritin light chain (Cat. No. ab69090, Abcam), transferrin receptor 1 (TfR1) antibody (Cat. No. ab84036, Abcam, Cambridge, UK), β-actin (Cat No. ab6276, Abcam, Cambridge, UK), α-tubulin (mouse monoclonal, Cat. No. ab7291, Abcam, Cambridge, UK), and GAPDH (Rabbit monoclonal, Cat. No. 2118, Cell Signaling Technology, Danvers, MA, USA). Primary antibodies were diluted 1:1,000 except for anti-HMGCS2 (1:2,000).

After three washes in Tris-buffered saline containing Tween 20, membranes were incubated for approximately 90 min at room temperature with horseradish peroxidase conjugated anti-rabbit or anti-mouse IgG (Cell Signaling Technology, 7074S and 7076S, respectively). Membranes were washed, developed with enhanced chemiluminescence substrate (Bio-Rad, 170-5061), and imaged using an iBright FL1500 system (Thermo Fisher Scientific). Band intensities were normalized to their respective internal controls. Normalized values were expressed relative to the corresponding controls.

### Immunofluorescence and confocal microscopy

Paraffin-embedded liver sections were deparaffinized in two changes of xylene for 3 min each and rehydrated in 100%, 90%, 80%, 70%, and 50% ethanol for 2 min each. Antigens were retrieved in sodium citrate buffer at 95 °C for 20 min [43]. Sections were blocked in 5% BSA in PBS for 2 h and incubated with rabbit anti-BDH1 (Abcam, ab193156, 1:400) overnight at 4 °C in a humidified chamber.

After three 5-min washes in PBS, sections were incubated for 2 h at room temperature with Alexa Fluor 488 or 647 conjugated anti-rabbit IgG (Invitrogen, A11008 or A31573, 1:400). Sections were washed three to four times in PBS for 5 min each and counterstained with DAPI for 5 min. After three additional 5-min washes, sections were mounted in ProLong Diamond Antifade Mountant (Invitrogen, P36970). Images were acquired on a Leica SP8 confocal microscope. BDH1 fluorescence intensity was quantified using Leica LAS X software and expressed relative to the corresponding control group.

### Computational analysis of the human BDH1 regulatory region

The human BDH1 sequence extending from −2,000 to +100 bp relative to the annotated transcription start site (TSS) was retrieved from the Eukaryotic Promoter Database (EPDnew, accession FP006531, promoter BDH1_1) [44]. The EPD motif search tool was used to screen this region for candidate PPARα/RXRα recognition sites with the JASPAR CORE 2018 vertebrate motif library [45] at a P value cutoff of 0.001. The 2,101-bp sequence was then scanned on both strands using a position weight matrix (PWM) derived from the JASPAR PPARA::RXRA profile MA1148.1. Each overlapping 18-bp window was scored in both orientations, yielding 4,168 scores. Positions were assigned to the midpoint of each window relative to the TSS. Windows were ranked by relative PWM score, and an 80% threshold was used to select candidate motifs [45].

### Statistical analysis

Statistical analyses were performed using GraphPad Prism 10 (GraphPad Software). Data are presented as mean ± standard error of the mean (SEM). Two groups were compared using a two-tailed Student’s t test. Comparisons involving more than two groups were performed using one-way analysis of variance followed by Tukey’s multiple comparisons test or Bonferroni-adjusted comparisons, as appropriate. P < 0.05 was considered statistically significant. Animal group sizes are indicated in the figure legends. For HepG2 studies, n denotes the number of independent experiments (n = 4), each performed in triplicate.

## Author Contributions

E.K. and J.P.G-P. designed the experiments. E.K., N.P., R.G., E.N., W.J.C., M.S.M., and O.K. performed the experiments and data analysis. E.K., N.P., E.N., and J.P.G-P. wrote and edited the manuscript. Funding and supervision by J.P.G-P. All authors have read and agreed to the final version of the manuscript.

## Data Availability Statement

The datasets generated and analyzed during the current study are available from the corresponding author on reasonable request.

---

**Supplementary Figure S1.**
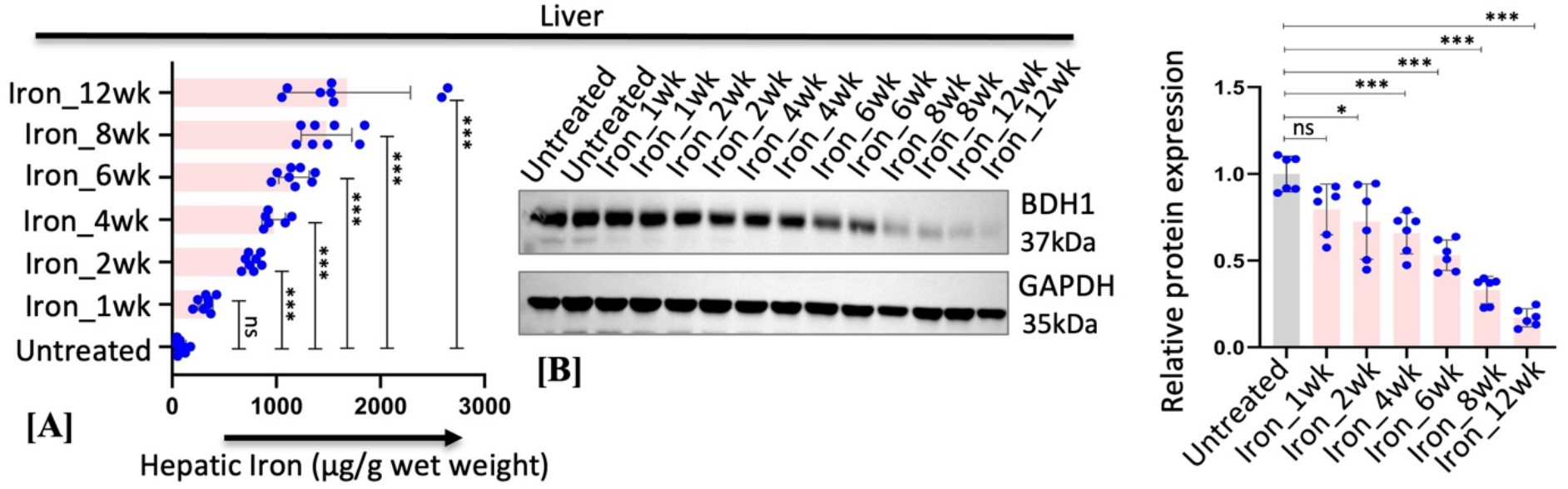
Temporal relationship between hepatic iron accumulation and BDH1 downregulation following iron dextran administration. (A) Hepatic iron concentrations in untreated mice and mice administered iron dextran for 1, 2, 4, 6, 8, or 12 weeks. Iron concentrations are expressed as µg of iron per g of wet liver tissue. (B) Representative hepatic BDH1 immunoblot and densitometric quantification normalized to GAPDH. Each treatment duration was compared with the untreated group. Data are mean ± SEM (n = 6-8 mice per group); ns, not significant; *P < 0.05, **P < 0.01, ***P < 0.001.

**Supplementary Figure S2.**
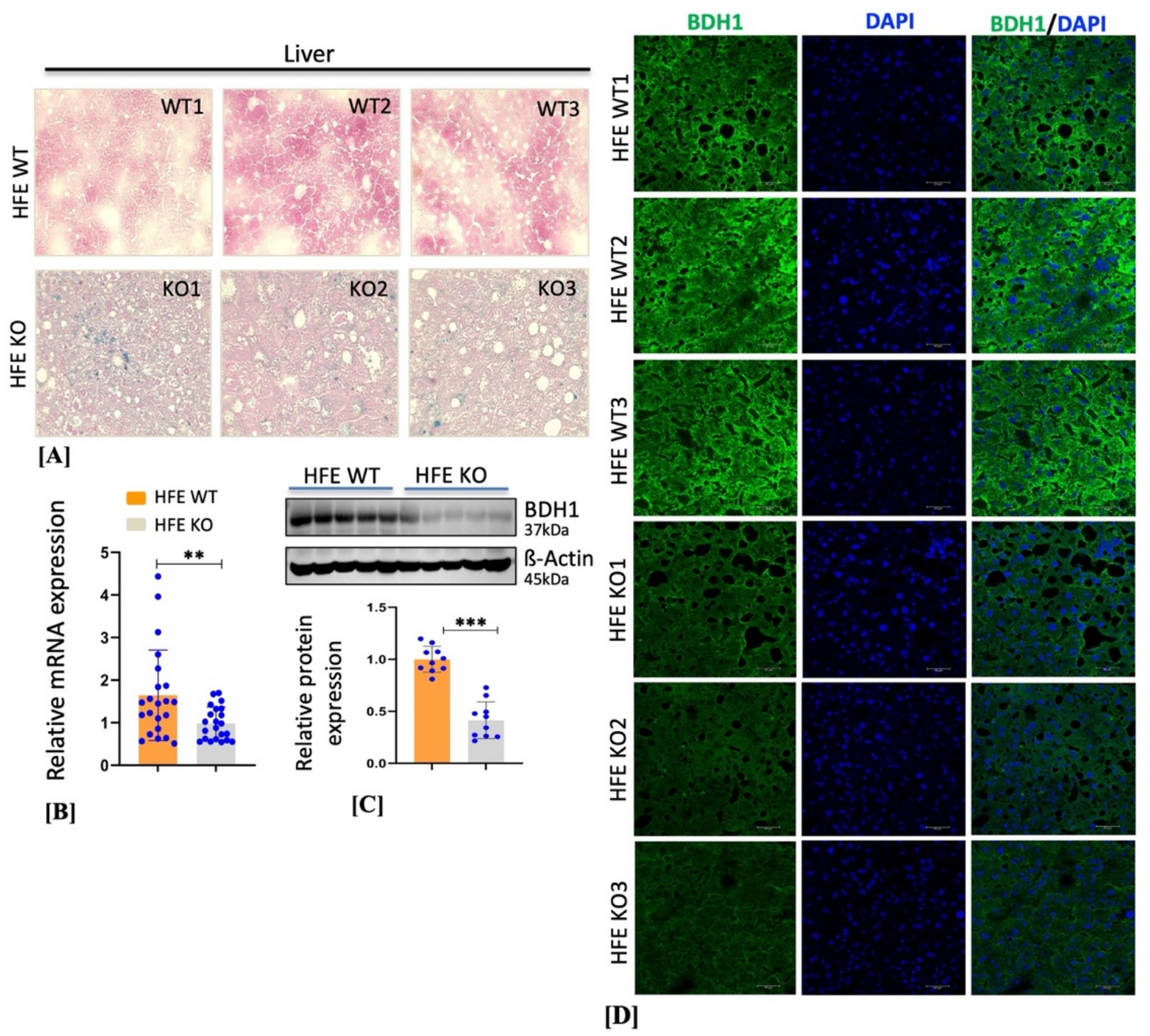
Hepatic BDH1 expression is reduced in Hfe-deficient mice. (A) Representative Perls’ Prussian blue staining of liver sections from wild type (WT) and Hfe knockout (KO) mice. (B) Relative hepatic Bdh1 mRNA levels measured by RT qPCR and normalized to 18S rRNA. (C) Representative hepatic BDH1 immunoblot and densitometric quantification normalized to β-actin. (D) Representative images of BDH1 immunofluorescence (green), DAPI-stained nuclei (blue), and merged channels. Images in (A) and (D) represent three mice per genotype. Scale bars in (D), 40 µm. Data are mean ± SEM (n = 8-20 mice per group); **P < 0.01, ***P < 0.001.

**Supplementary Figure S3.**
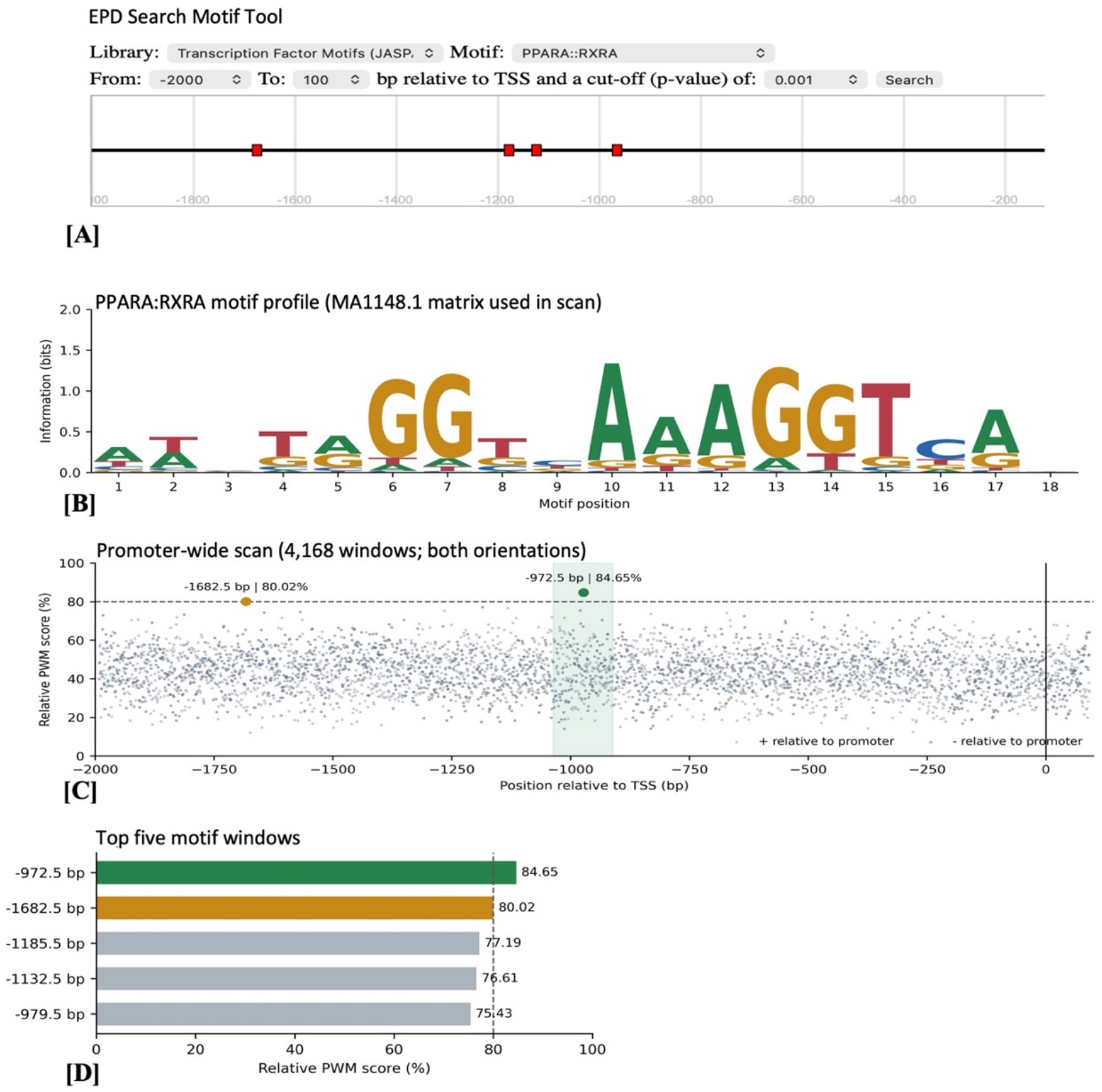
In silico identification of putative PPARα/RXRα recognition motifs within the human BDH1 promoter. (A) The EPDnew motif search identified four putative PPARα/RXRα recognition sites within the human BDH1 regulatory region spanning −2,000 to +100 bp relative to the annotated transcription start site (TSS). Red squares indicate candidate sites identified using a P value cutoff of 0.001 (Eukaryotic Promoter Database, FP006531, promoter ID BDH1_1). (B) Sequence logo representing the nucleotide binding preferences of the PPARα/RXRα heterodimer derived from the JASPAR position frequency matrix MA1148.1. (C) Relative position weight matrix (PWM) scores for 4,168 sequence windows across both DNA strands, plotted according to their midpoint relative to the TSS. The vertical line indicates the TSS, and the dashed horizontal line represents the predefined relative PWM score threshold of 80%. (D) The five highest scoring sequence windows ranked by relative PWM score. Two candidate motifs exceeded the 80% threshold (vertical dashed line), with relative scores of 84.65% at −972.5 bp (green) and 80.02% at −1,682.5 bp (ochre).

**Table S1.**
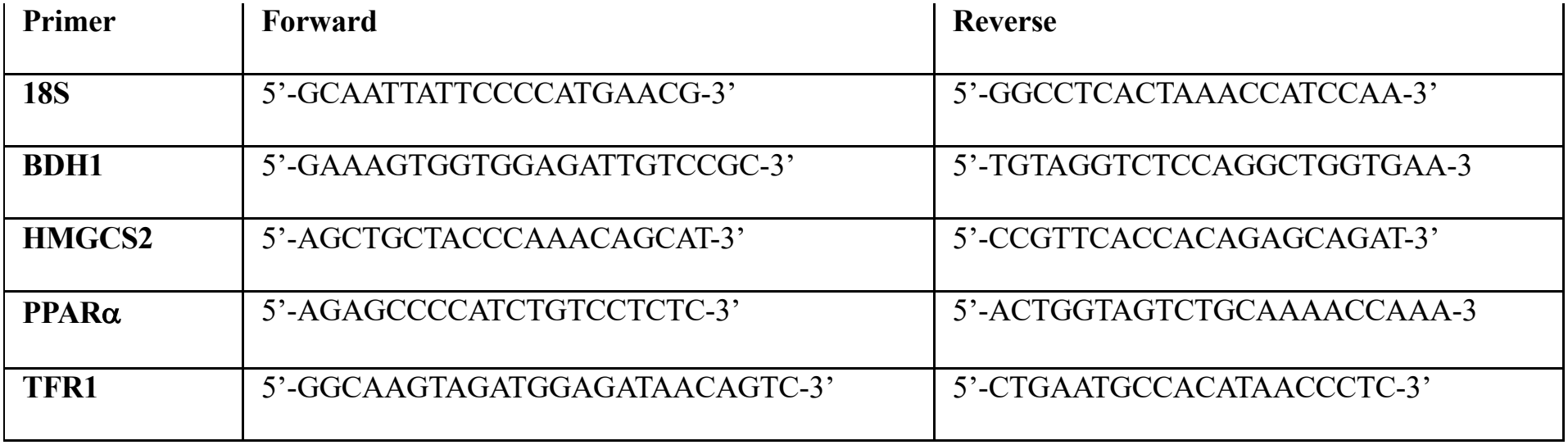
Mouse primers used for RT qPCR.

